# A droplet microfluidics platform for the ultrahigh-throughput evolution of photosynthesis

**DOI:** 10.64898/2026.12.05.771639

**Authors:** Aaria Chakrabarti, Xiangying Guan

## Abstract

Photosynthetic carbon capture offers the greatest possible hope for reducing the global carbon footprint and the marine microorganism, phytoplankton, is responsible for nearly 50% of global carbon fixation. Within the biological cycle of carbon fixation, the Calvin cycle, which takes place within phytoplankton and the stroma in green plants and accounts for between 90 and 95% of global carbon fixation, the enzyme Rubisco catalyzes the rate limiting step of the Calvin cycle. Existing directed evolution platforms for engineering carbon capture via photosynthesis are limited to bacterial growth selection systems, with modest throughput and with improvements largely limited to the expression level of the Rubisco enzyme that are unlikely to translate into significantly improved carbon capture within the native host. Synthetic evolution platforms based on the artificial selection of protocells whose fitness is based solely on carbon fixation by the Calvin cycle have the potential to significantly improve the throughput of selection for desired properties, including improvements in catalytic activity. While droplet microfluidics enables such artificial selection, droplet-compatible carbon capture screening assays are necessary to distinguish and sort positive from negative variants. Here, we present an ultrahigh-throughput droplet microfluidics platform for the artificial evolution of Rubisco activity. We implement a novel artificial fluorescent Calvin cycle within cell-sized droplets, creating photosynthetic protocells that are thereby sortable based on catalytic activity. We show that the platform can sort 250,000 photosynthetic protocells in 20 minutes, thereby offering the opportunity to screen millions of Rubisco variants per day, and has a high signal-to-noise ratio characterized by its ability to distinguish between wild-type and mutant phytoplankton Rubiscos which have superior catalytic activity. Our methods can be applied to explore the fitness landscape of Rubisco in ultrahigh throughput towards the goals of understanding the scope of possible improvements and potentially creating synthetic organisms with greatly improved carbon capture capabilities.

## INTRODUCTION

Global carbon dioxide (CO_2_) emissions have risen significantly, from ∼0.8 billion metric tons annually at the start of the global industrial revolution in the 1870s to ∼38 billion metric tons in the present day. While CO_2_ is crucial for life on earth, the sharp increase in its level has enormous adverse consequences, including increased acidity in the oceans and loss of habitat for thousands of species.

Marine photosynthetic microorganisms, namely phytoplankton, account for ∼50% of global carbon fixation by photosynthesis (PS) in the biosphere. The efficiency of PS by such microrganisms is largely based on the catalytic or enzymatic activity of the enzyme ribulose-1,5-bisphosphate carboxylase oxygenase (Rubisco), which catalyzes the first and rate-limiting step of the Calvin cycle, whereby the sugar ribulose-1,5-bisphosphate, along with CO_2_ is converted to two molecules of the 3-carbon compound 3-phosphoglycerate. This is the dominant pathway of inorganic carbon fixation in the biosphere. In photosynthetic bacteria, Rubisco resides within the carboxysomes, or polyhedral protein microcompartments within the organism, which concentrate, or enrich, CO_2_ over O_2_, thereby rendering the binding affinity of Rubisco for CO_2_ less critical^1^. Nevertheless, the catalytic rate of Rubisco remains crucial for the speed and efficiency of PS. As the most abundant enzyme on earth, Darwinian evolution has made Rubisco highly optimized for its functionality. However, its amino acid sequence is highly constrained and difficult to improve on a timeframe necessary to meet the global climate crisis.

Long ago, when the earth was young, global CO_2_ levels were highly elevated and O_2_ was scarce. However, with the great oxidation event, O_2_ levels skyrocketed, and CO_2_ levels plummeted to become far lower than that of O_2_. The recent rapid rise in the CO_2_ levels, however, has led to the excess amount of CO_2_ -- that is not part of the natural cycle of CO_2_ being produced and subsequently fixed -- to accumulate over time. This excess CO_2_ cannot easily be fixed by photosynthetic organisms as the slow-progressing natural evolution of Rubisco is unable to keep pace with rapidly rising CO_2_ levels. Therefore, genetic modifications to the naturally occurring Rubisco are necessary to fix this excess CO_2_ with sufficient efficiency.

In addition to photosynthetic bacteria, agricultural green plants also carry out what has been coined “C3 photosynthesis” using Rubisco^2^. However, such Rubisco has a far lower catalytic rate than that of photosynthetic bacteria although it has a superior binding affinity for CO_2_ than the latter.^3^ Unlike photosynthetic bacteria, green plants do not possess carbon-concentrating carboxysomes and PS is, instead, carried out in the chloroplast. Rubisco in general has a fundamental tradeoff between the catalytic rate and the binding affinity for CO_2_ (or the selectivity for CO_2_ rather than O_2_).^4^ As one of these quantities increases, the other reduces, and as CO_2_ rises, the optimal tradeoff also changes. While improving plant Rubisco activity is a highly sought after goal for improving crop yields, improving Rubisco activity in photosynthetic bacteria is much more relevant to combating global climate change through carbon capture, as it is infeasible to genetically engineer any substantial fraction of the world’s plant life.

Form I Rubiscos are typically found in the majority of photosynthetic oxygenic organisms, such as algae, plants and photosynthetic bacteria (cyanobacteria) and stabilize four homodimers of large, or L subunits as hexadecameric L8S8 complexes using eight small, or S subunits. Unlike plant Rubiscos, where K_m_ improvements are relevant to improving catalytic activity *in vivo*^2^, K_m_ for CO_2_ is largely irrelevant for cyanobacterial Rubisco photosynthesis, due to carboxysomes. Thus, engineering Rubisco to improve carbon capture focuses improvements in the enzyme’s catalytic rate v_max_, instead of K_m_.

Early work on Rubisco directed evolution was done by Parikh et al.^5^ who introduced a *Synechococcus sp.* PCC 7002 Rubisco mutant with 12% higher efficiency but with limited screening. In summary, they used a Rubisco-dependent Escherichia-coli in which the Calvin cycle is reconstituted in order to conduct the directed evolution of cyanobacterial Form I Rubisco. Subsequent analysis of the selected mutants concluded that the improvements occurred primarily in enzyme expression levels^6^. Similar results were obtained in other Rubisco directed evolution studies^7^ in other cyanobacterial strains, including the identification of additional mutations that conferred some improvements in growth through enhanced photosynthesis.

To address the above issue, Cai et al.^8^ minimized the possibility of selection of the undesired expression-improved mutants via enhancing the expression levels of WT Rubisco enzymes in *E. coli* through optimizing the expression conditions and by overproducing the Rubisco-specific molecular chaperone. When the functional expression of Rubisco in *E. coli* reached a saturated level, the expression level could barely be further optimized via several point mutations. Thus, the emergence of activity-improved mutants became a possibility. By one round of evolution, a *Synechococcus sp.* PCC 7002 Rubisco mutant with both D82G and E49V substitutions within the small subunit was selected from a library of over 15,000 mutants and, in specific carboxylation activity, this particular mutant showcased an 85% increase. Finally, the small subunit E49V mutation was theorized, through a specified interaction with the large subunit Q225, to influence holoenzyme catalysis.

Hoffmann et al.^9^ used *Synechocystis sp.* PCC 6803 cyanobacteria for screening by heterologously expressing the Rubisco gene from *Gallionella sp.* in this particular host rather than *E. coli* as the selection host. They used cyanobacterial growth as a competitive selection method, which does not isolate the Rubisco enzyme activity as the sole property being selected for but involves other effects that contribute significantly to survival. They created 16 mutants, their goal being not to perform a high-throughput screening study, but rather to develop an optimized selection platform with the ability to rank order Rubisco enzymes in terms of activity based on their carboxylation activities under varying CO_2_ levels. The throughput of the platform, which is essential to discovering the most improved Rubisco variants, was not established in this work.

The artificial evolution of Rubisco would be significantly advanced in both accuracy and throughput via ultrahigh-throughput synthetic evolution platforms, including those that are non-reliant on bacterial growth for selection. We develop a sensitive fluorescence-based synthetic Calvin cycle to enable the highly sensitive ranking of alterations in Rubisco activity. This fluorescent and synthetic Calvin cycle is reconstituted within cell-sized microemulsion^10^ droplets. We demonstrate the ability of the platform to screen over 250,000 droplets in 20 minutes via fluorescence-activated droplet sorting on the basis of a gate fluorescence corresponding to the desired improvement in Rubisco activity. Furthermore, employing the activity-enhanced D82G/E49V mutant of *Synechococcus sp.* PCC 7002 reported in the literature cited above, we show that our platform enables the nearly complete separation of higher activity Rubiscos from WT PCC 7002 Rubisco. Specifically, we show that the negatively sorted fraction of droplets contained 98% of WT droplets whereas a mere 2% of WT droplets were contained in the positively sorted fraction. We also demonstrate the ability to dramatically enrich a Rubisco enzyme pool for far more efficient Rubisco variants despite lower expression levels compared to that of the WT enzyme. Such enrichment was also demonstrated when active enzyme mutants were rare in the variant pool, enabling the identification of such improved variants from diverse and large enzyme libraries, which can be synthetically generated from both naturally occurring Rubisco sequences from phylogenetic analyses and unnatural mutations. In short, our platform enables the ultrahigh-throughput exploration of the evolutionary fitness landscapes of Rubisco enzymes.

## RESULTS

### Synthetic fluorescent Calvin cycle protocell evolution platform

Engineering the chemistry of carbon fixation involves engineering Calvin cycle enzymes, particularly rubisco, in the lab. This requires first an artificial Calvin cycle to be made in the lab. The rate of carbon fixation by the artificial Calvin cycle is usually measured by ultraviolet (UV) absorbance (of NADH) and its rate of change over time. This standard UV absorbance assay synthetic Calvin cycle^11^ is comprised of the following enzymes (**Fig. 1**): Rubisco, 3-phosphoglycerate kinase (PGK), glyceraldehyde-3-phosphate dehydrogenase (GAPDH), with substrates ribulose-1,5,-bisphosphate (RuBP), ATP and NADH. PGK and GAPDH are of bacterial origin and easily overexpressed. However, this UV assay is neither sensitive nor fast enough to be suitable for high-throughput synthetic evolution where millions of genetically modified variants of the rubisco enzyme need to be tested for identifying the top performing ones. To address this shortcoming, we developed the synthetic evolution platform depicted in **Fig. 1**.

**Fig. 1.**
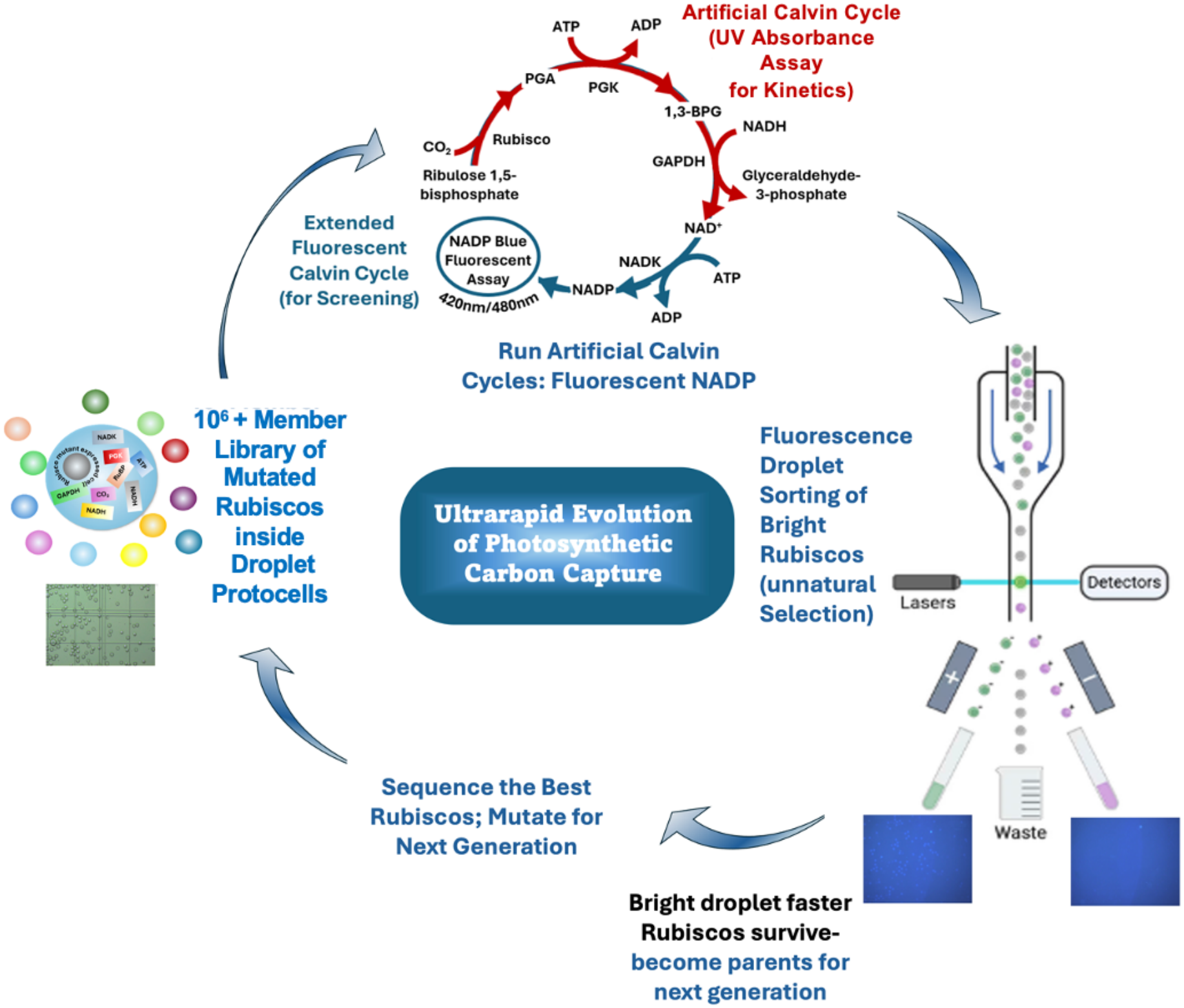
Artificial photosynthetic protocell evolutionary selection. *Clockwise from left*: Diversified Rubisco gene libraries are expressed within *E. coli* cells encapsulated within cell-sized double emulsion droplets, which also contain all the reagents needed to run the Calvin cycle up to the generation of glyceraldehyde-3-phosphate and NAD^+^, which is converted to NADP^+^ by the enzyme NADK to generate a fluorescent signal. Following enzyme expression and cell lysis within the protocells, the reactions are initiated, with more active Rubisco variants producing greater fluorescence. The protocells are sorted using fluorescence-activated droplet sorting (FADS) and the evolutionary cycle is repeated after next-generation sequencing to identify the best parents for the next generation.

While the rate of change of [NADH] is measured by UV absorbance for kinetic analysis of pure Rubisco enzymes, for high-throughput screening of crude enzymes, we convert NAD^+^ to NADP^+^, which can activate a fluorescent probe for fluorescence-based readout. To develop a synthetic evolution system that allows us to subject millions of possible Rubisco variants to selection for greater efficiency, we create artificial cells, or protocells, whose survival would be dependent solely on their ability to fix carbon. Millions of these protocells can be within a single test tube, with each having a different Rubisco reside within it. These protocells were built based on the theory of emulsions, with double emulsions (water-oil-water) mimicking cells. The fluorescent artificial Calvin cycle is inserted within these protocells. Fluorescence microscopy demonstrates the protocells with highly active Rubisco enzymes glow more brightly while those that do not are darker. Finally, a fluorescence-activated cell sorting instrument capable of sorting droplets based on brightness selects the fittest Rubiscos from among huge populations of less active Rubiscos.

To summarize, our ultrahigh-throughput platform is critical for enabling high-throughput screening/selection of variants from mutant libraries, with significantly improved signal-to-noise ratio for crude enzymes. It overcomes the two primary deficiencies of bacterial survival-based selection platforms in the existing literature, namely their much lower throughput and the observation that they do not isolate selection for activity of Rubisco alone.

### UV kinetic assay for purified Rubisco activity

As a first step in the aforementioned selection platform development, we applied the standard UV absorption assay using the partially reconstituted Calvin cycle depicted in **Fig. 1**, comparing multiple Rubisco enzymes in order to analyze the kinetics of these enzymes and establish a point of comparison for the newly developed extended fluorescent Calvin cycle. For PCC 7002 Rubisco, the Rubisco enzyme of interest for engineering, we identified a suitable saturating [NaHCO_3_] because the application of interest is to improve the carboxylation activity within carboxysomes where the concentration is saturating, i.e., to improve the maximal catalytic rate v_max_ rather than K_m_ for CO_2_ of the enzyme. PCC 7002 Rubisco was expressed in *E. coli* and purified for this purpose, as described in Methods. Gene synthesis was used to prepare the double WT Rubisco and mutant D82G/E49V genes.

### Kinetic characterization of Rubisco WT and mutant activities

Kinetic characterization of PCC 7002 Rubisco was carried out for the WT and D82G/E49V double mutant. This particular double mutant D82G/E49V was chosen for comparison to WT because it was identified in activity-based screens for Rubisco activity that maximized the expression level of the enzyme, thereby rendering the latter less relevant to selection^8^. The carboxylation rate was measured as a function of [NaHCO_3_] for reasons described in the previous paragraph. We confirmed^8^ (**Table S1, Supporting Information**) that the v_max_ of PCC 7002 Rubisco is increased in the double mutant D82G/E49V, but the K_m_ is also increased in this mutant (affinity of mutant Rubisco for CO_2_ is lower, requiring more CO_2_ for same activity). This means the specific activity is higher for the double mutant. The expression level of D82G/E49V, on the other hand, is lower than that of WT. The dependence of total enzyme activity on [Rubisco] is also reported in **Table S1.** The total Rubisco activity per *E. coli* expresser cell at saturating [NaHCO_3_], which is critical for protocellular selection assay development, is discussed below.

### Fluorescence Screening Assay for Rubisco Variants

Next, we sought to convert NAD^+^ to NADP^+^ for fluorescence-based readout suitable for high-throughput selection/screening. While [NAD] cannot be easily converted into a fluorescent signal, fluorescent readout of the artificial Calvin cycle is possible if NAD^+^ is phosphorylated into NADP^+^, due to the availability of fluorescent probes that are activated by NADP^+^.

NAD kinase (NADK)^12^ is the only known enzyme that converts NAD^+^ to NADP^+^. We use human NADK^13^. Dependence of fluorescence on [NADP] was assessed via spectrophotometry using NADP^+^ standards in **Fig. 2A**, demonstrating a wide dynamic range extending to single-digit or submicromolar [NADP], supporting high sensitivity. Expressing the plant glyceraldehyde-3-phosphate dehydrogenase enzyme (GAPDH) instead of bacterial GAPDH for the direct conversion of NADPH to NADP^+^ with probe coupling for a fluorescent Calvin cycle assay is much more difficult, because plant GADPH is much more challenging to overexpress in *E. coli* and purify synthetically compared to doing so for *E. coli* GADPH, as is the case with other plant enzymes like Rubisco itself. It is thus far preferable to extend the Calvin cycle to produce NADP^+^ using NADK. In addition, whereas the Calvin cycle typically uses NADPH instead of NADH as a redox cofactor, procurement of NADPH is much more challenging than that of NADH.

**Fig. 2.**
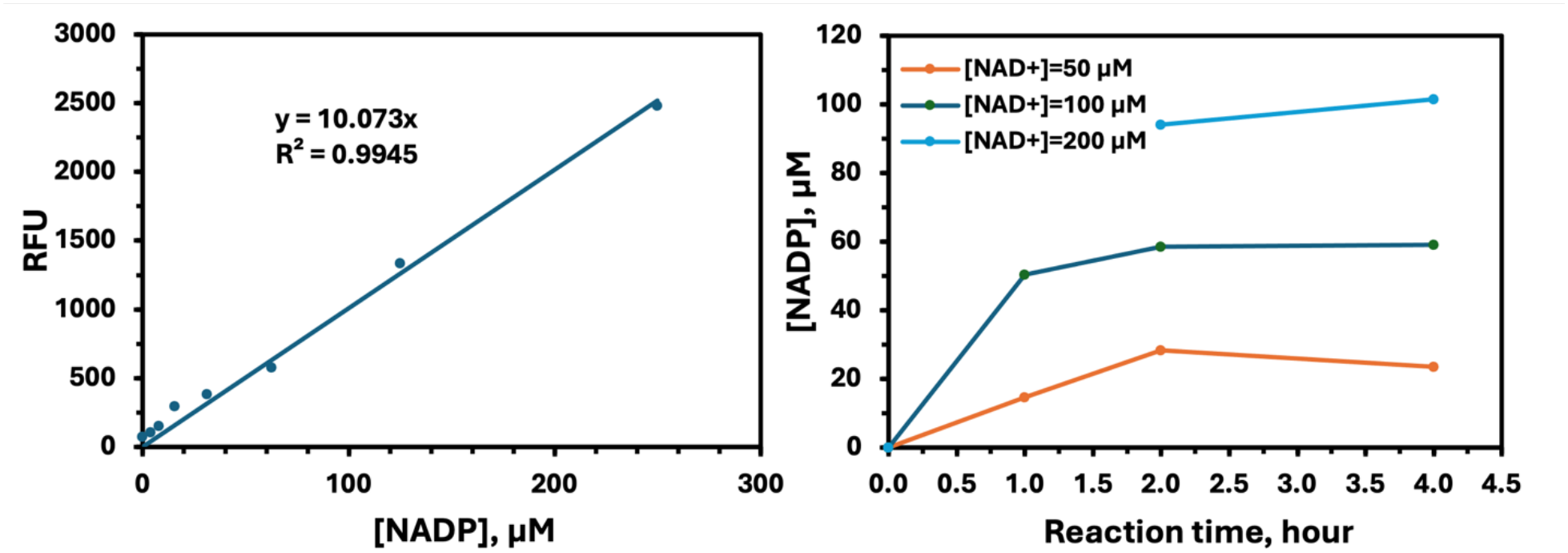
NADP^+^ formed from different amounts of NAD^+^ by NAD kinase (NADK)-catalyzed phosphorylation. Human NADK at a concentration of 1 ug/50 uL was used to catalyze the conversion of specified concentrations of NAD^+^ into NADP^+^, with the concentration of NADP^+^ determined using a fluorescent probe and all reactions having been conducted at 37 °C. The fluorescence was measured (420 nm excitation, 470 nm emission) in a spectrophotometer and was converted to [NADP] using the depicted standard curve.

While the NADK reaction is reversible within some organisms, the equilibrium constant for the reaction:

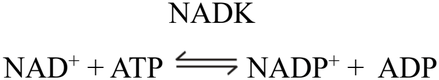

is approximately 100 for human NADK at 26 °C^14^, rendering it effectively irreversible, due to the low uM K_d_ of NAD^+^ for NADK. This renders the conversion of NAD^+^ produced by the Calvin cycle into NADP^+^ by NADK highly efficient. In **Fig. 2B**, this conversion is monitored with the temperature set to 37 °C to accelerate the reaction. High concentrations (e.g., mM) of NADH/NADPH have been shown to exert an inhibitory effect on the NADK enzyme^12^, and some NADK variants can also be inhibited by NADP^+^. In **Fig. 2B**, the conversion rate of NAD^+^ to NADP^+^ by NADK reduced after 1-2 hrs. However, human NADK is generally insensitive to inhibition by NADP^+^, and reaction conditions may be chosen accordingly to apply the method in fluorescent kinetic assays. For screening and selection applications, this effect is inconsequential. We apply this extended fluorescent Calvin cycle assay for endpoint (fixed time) activity comparisons between Rubisco variants, i.e. for screening and selection, where only rank ordering of activities of variants is relevant. **Table 1** shows how the rank ordering of variant activities is consistent between the UV and fluorescence assays, establishing the latter’s suitability for high-throughput screening and selection.

**Table 1.** Ranks of Rubisco activities using fluorescent Calvin cycle assay. The catalytic activities of several Rubisco enzymes from photosynthetic bacteria (*Synechococcus sp.* PCC7002, PCC7942) and plants (spinach, R-8000) were measured using UV absorbance of NADH and two variants of the extended fluorescent Calvin cycle. 7942_1, 2 refer to two batches of the same Rubisco purified separately. Method 1 and Method 2 for the both refer to the fluorescence-based Rubisco assay differing in the time at which NADK is added and the reaction temperature.

|  | **Activity, U/mg** |  |  |
|  | **Method 1 (25<sup>o</sup>C)** | **Method 2 (37<sup>o</sup>C)** | **UV (25<sup>o</sup>C)** |
|---|---|---|---|
| **PCC7002** | 4.923 | 6.790 | 3.670 |
| **PCC7942_1** | 2.822 | 2.350 | 1.540 |
| **PCC7942_2** | 1.105 | 0.956 | 1.440 |
| **Sigma R-8000** | 0.129 | 0.084 | 0.890 |

An important advantage of the fluorescence assay compared to the UV assay is that it measures the production of an analyte that is initially absent in the reaction mixture, which reduces the background signal, in addition to the improved dynamic range and reduced background noise characteristic of fluorescence compared to UV absorbance. For kinetic assays of Rubisco activity, it is possible to conduct the NADK reaction at 25 °C, if sufficient NADK enzyme is used such that NAD^+^ conversion to NADP^+^ occurs significantly faster than Calvin cycle production of NAD^+^. However, these conditions were not used herein, because the applications of interest were screening and selection.

The extended fluorescent Calvin cycle was run in two formats (Methods 1 and 2, respectively). In Method 1, NADK is added after the reaction, following which the incubation temperature is raised from 25 °C (optimal temperature for Rubisco) to 37 °C (optimal temperature for NADK); prior to adding NADK, Rubisco is deactivated by raising the temperature to 90 °C for 2 min. In Method 2, NADK is added alongside the other Calvin cycle enzymes, and the Calvin cycle reactions are conducted at 25 °C to produce NAD^+^. The temperature is raised to 37 °C to convert NAD^+^ to NADP^+^ at a higher rate after the specified Rubisco reaction time has elapsed, or maintained at 37 °C throughout (the former resulting in a more accurate measurement of Rubisco activity). Method 2 (one-pot) is required to implement the cycle within droplets containing single cells with Rubisco variants. The temperature stability of NADP^+^ was also studied. NADP^+^ does not degrade appreciably under the conditions applied, even above 50 °C (data not shown).

### Rubisco activity crude screening assay

Having established the suitability of the extended fluorescent Calvin cycle for endpoint activity assays of purified Rubisco activity, for the required screening and selection applications, we needed to establish its performance on Rubisco from crude cell lysate, comparing to that of UV absorbance. We also needed to establish the ability of the assay to distinguish mutant vs WT Rubisco activity for sufficiently active mutant enzymes in crude cell lysate. In addition, because droplet-based high-throughput selection assays require each enzyme variant to be expressed in a single cell per droplet, it was necessary to evaluate the dependence of crude Rubisco enzyme activity on the cellular concentration. Finally, the product formation over 24 hours was studied in order choose the optimal reaction time suitable for sufficient NAD and hence NADP formation to achieve a threshold signal-to-noise ratio while maintaining sufficient differentiation between mutant and WT Rubiscos.

**Fig. 3A,B** display the results of the UV kinetics assays evaluating the dependence of NAD^+^ formation on cell concentration and reaction time. The reaction displays two-stage behavior. The rate of reaction was estimated in both stages, as depicted in **Fig. 3C-E**. It was observed that the ratio of mutant to WT activity (the NAD^+^ formation) increased for a larger number of cells, with the ratio at 2 hrs increasing from 1.224 at 6.18 million cells to 3.388 at 170.45 million cells, and the ratio at 24 hrs increasing from 1.03 at 6.18 million cells to 2.452 at 170.45 million cells.

**Fig. 3.**
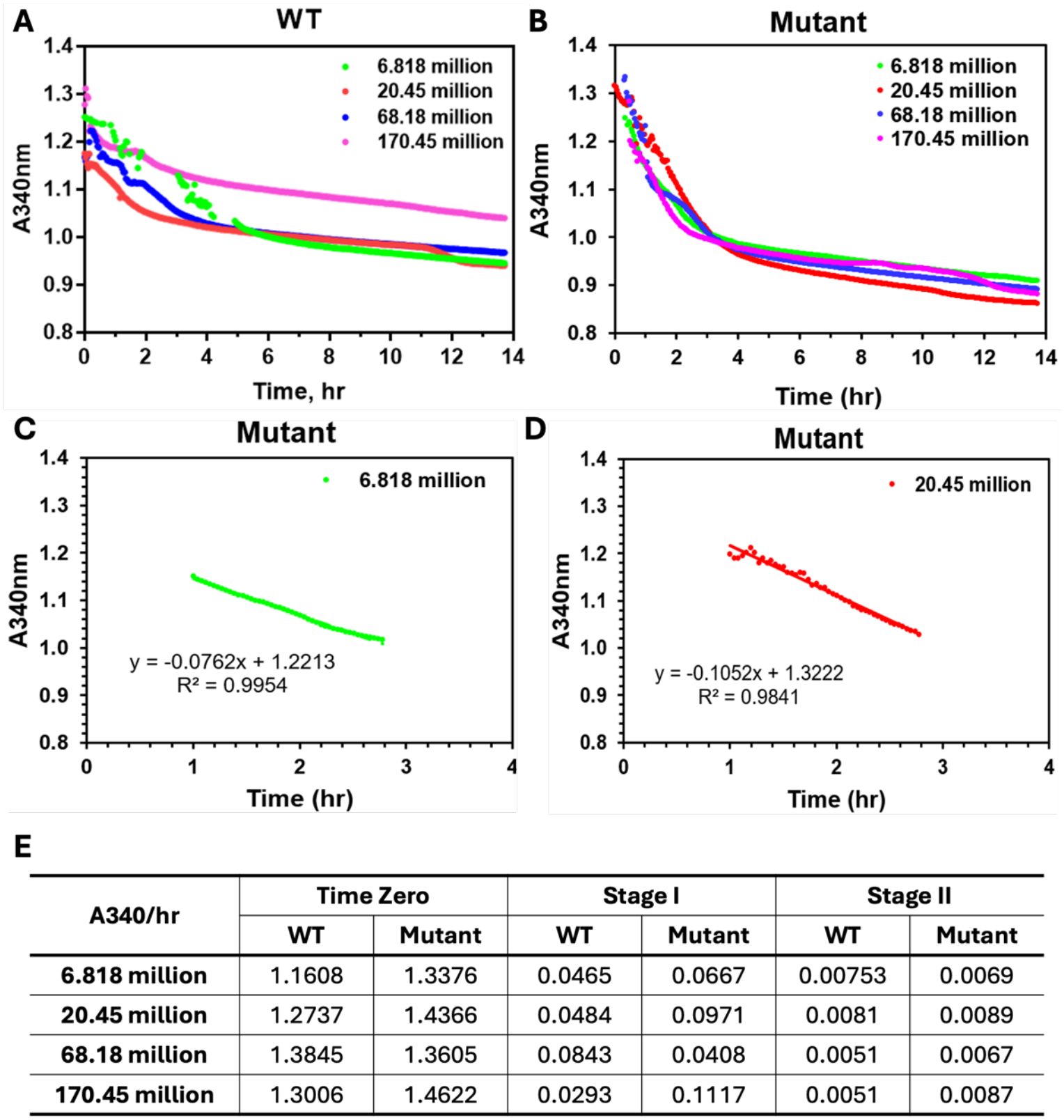
Effect of cell # and reaction time on Rubisco crude cell lysate-catalyzed carboxylation. **(A,B)** UV absorbance of NADH was used to monitor enzyme activity from lysate of cell-expressed Rubisco over 24 hrs. **(C,D)** The rate of change of absorbance of NADH was roughly constant during the hrs 1-3 of the reaction (stage I), and again over hrs 4-24 (stage II). **(E)** Reaction rates at the initial time, stage I and stage II. Reactions were conducted using 3-fold serial dilutions in 50uL volume within the UV plate reader. To quantify the biphasic kinetics of Rubisco carboxylation, time-course absorbance data (A340nm) were partitioned into two distinct linear regions. Ordinary least-squares (OLS) linear regression (A340nm = Slope * t + Intercept) was applied independently to each stage for all tested concentrations. The absolute value of each slope (in ΔA340nm/hr) was taken as the apparent rate of NADH consumption for that respective phase.

Additionally, it was observed that the ratio of mutant to WT activity diminishes over longer reaction times, as shown above in the contrast between 1.224 and 1.03, as well as the contrast between 3.338 and 2.452 at 6.18 million and 170.45 million cells respectively. Furthermore, the increase in NAD^+^ decreases with an increasing cell number, with the mutant benefiting more with an increasing cell number compared to the WT. Finally, the effect of the reaction time on NAD^+^ formed is significant, with a minimum ratio of 1.665 and a maximum ratio of 2.92 between 2 and 24 hrs in terms of the NAD^+^ formed. This information was used to determine the optimal reaction conditions for the corresponding cellular droplet assays.

The concentration of Rubisco produced by a single cell within a droplet was calculated for both WT and mutant Rubisco variants, based on the measured protein expression per cell (2.4 x 10^-5^ ug/uL Rubisco for droplets with 1 cell). 1uL cell lysate contains 108 million cells. We note that while Cai et al. overexpressed the folding chaperone to minimize the effects of mutant/WT expression level differences^8^, our goal was to assess the ability to distinguish mutant and WT Rubiscos based on differences in their total activities, not only their specific activities, since total activity is what is relevant in carbon capture.

As can be observed from **Fig. 3**, the UV absorbance assay measurements for lower cell concentrations display significantly more noise, resulting in less accurate rate estimates. The fluorescence-based extended Calvin cycle was expected to display higher sensitivity than the conventional UV Calvin cycle assay for Rubisco activity. We evaluated the signal-to-noise (sensitivity) properties of the fluorescence-based extended Calvin cycle to that of the UV absorbance assay, for Rubisco from crude cell lysate (**Fig. 4**) using two different cellular concentrations and comparing to the activities of one specified concentration of pure Rubisco enzyme measured using these two assays. The results in **Fig. 4A,B** demonstrate a very close correspondence between the two assays at these cellular concentrations, as well as similar activity values from the two assays for pure Rubisco mutant and WT enzymes (with mutant significantly more active than WT at saturating [NaHCO_3_]). In addition, they reveal that for cellular concentrations in this range, the margin of activity enhancement between the mutant and WT enzyme remained approximately the same. **Fig. 4C-E** demonstrate, on the other hand, that the UV assay displays significantly lower sensitivity than the fluorescence-based assay / poor signal-to-noise at the single-digit uM concentrations of NAD^+^ that are produced by lower cell concentrations. This is consistent with a comparison of the standard curves for NADH and NADP^+^ using absorbance and fluorescence at single digit uM concentrations, respectively.

**Fig. 4.**
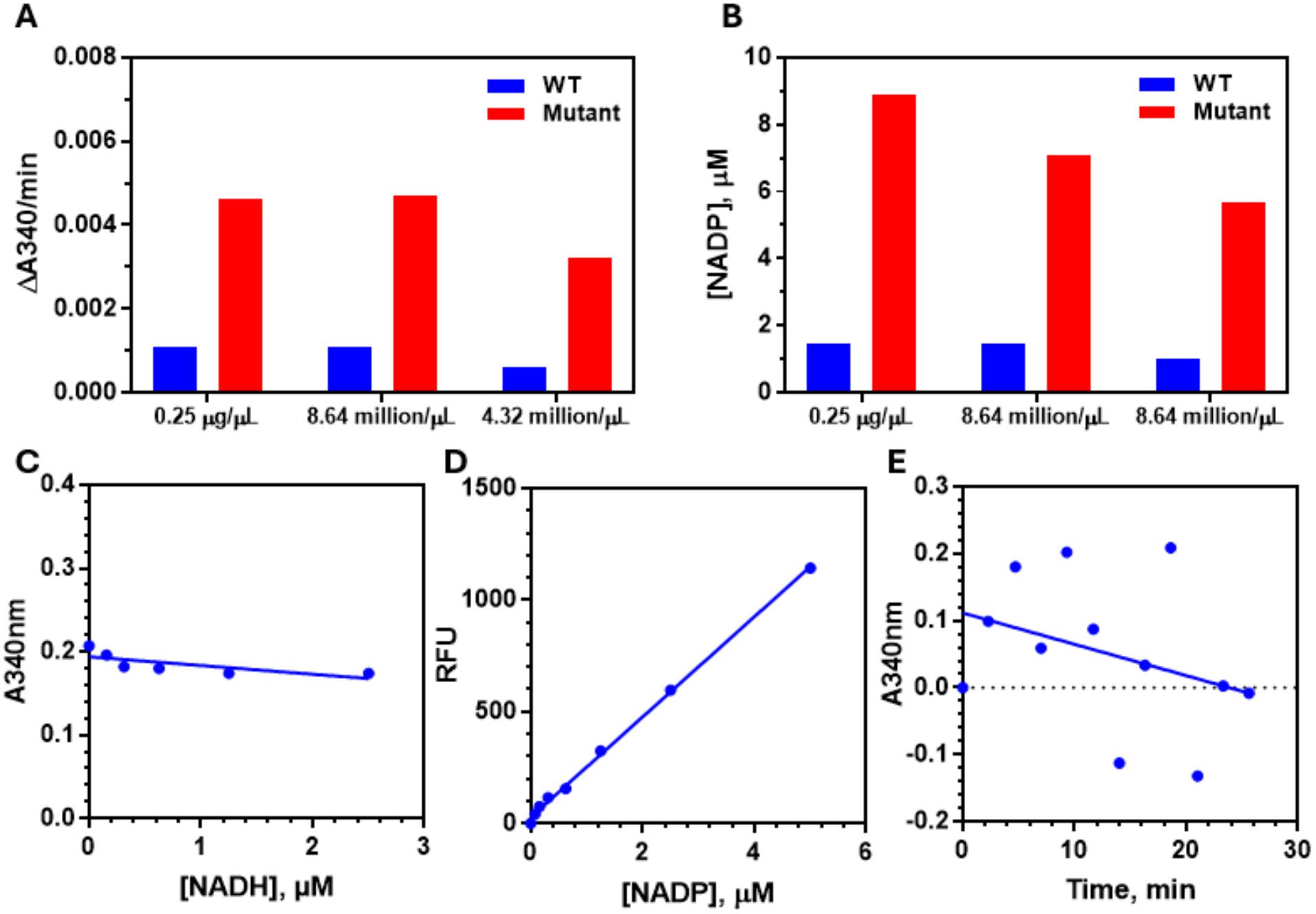
Comparison of UV and fluorescence-based crude cell lysate Rubisco assays. Crude cell lysate (denoted by cell #) and purified Rubisco assays (denoted by ug) were compared side-by-side using **(A)** UV **(B)** fluorescence, within 50uL microplate wells. **(C,D)** standard curves for NADH absorbance and NADP-associated fluorescence establish the sensitivity/dynamic range of the assays for low uM [NAD] and [NADP]. **(E)** 108 million cell lysate / 50uL reaction monitored by UV. Mutant = D82G/E49V.

### Microscopic discrimination of droplets based on NADP levels

The aforementioned Rubisco activity assays using crude lysate were conducted in solution. We encapsulated the extended fluorescent Calvin cycle in ∼30 *μ*m microemulsion droplets prepared using microfluidics, to create the desired photosynthetic protocells for artificial evolution of Rubisco activity.

As a first step, we investigated the fluorescence intensities of NADP^+^ standards at specified concentrations within water-in-oil microemulsion droplets. Because droplet sorting using fluorescence-activated cell sorters (fluorescence-activated droplet sorting, or FADS) requires an outer aqueous phase, we also converted such water-in-oil droplets into water-in-oil-in-water double emulsions. As described in Methods, first, water-in-oil (w/o) primary emulsions were prepared using FluoSurf in HFE7500 for the oil phase. A 30 *μ*m fluorophilic chip in a computer-controlled microfluidic droplet generator was used to generate a 20 *μ*m, monodispersed, primary emulsion (PE), whereas for double emulsion preparation, a 30 *μ*m hydrophilic chip was used with an outer carrier phase containing 1% Tween-20, 2% Pluronix F68 in 1x PBS, generating 30 *μ*m DE droplets.

To evaluate the ability to distinguish between microemulsion droplets containing varying concentrations of NADP^+^ to be produced by the artificial fluorescent Calvin cycle, we mixed PE droplets containing 0uM, 15uM and 200uM NADP^+^ in a single microscope slide (**Fig. 5, Top**). We then quantified the intensities of the droplets by fluorescence microscopy using 420 nm excitation and 480 nm emission wavelengths (**Fig. 5, Bottom**). Using quantitative fluorescence imaging, we were able to clearly distinguish the droplet populations of 0uM, 15uM and 200uM NADP^+^.

**Fig. 5.**
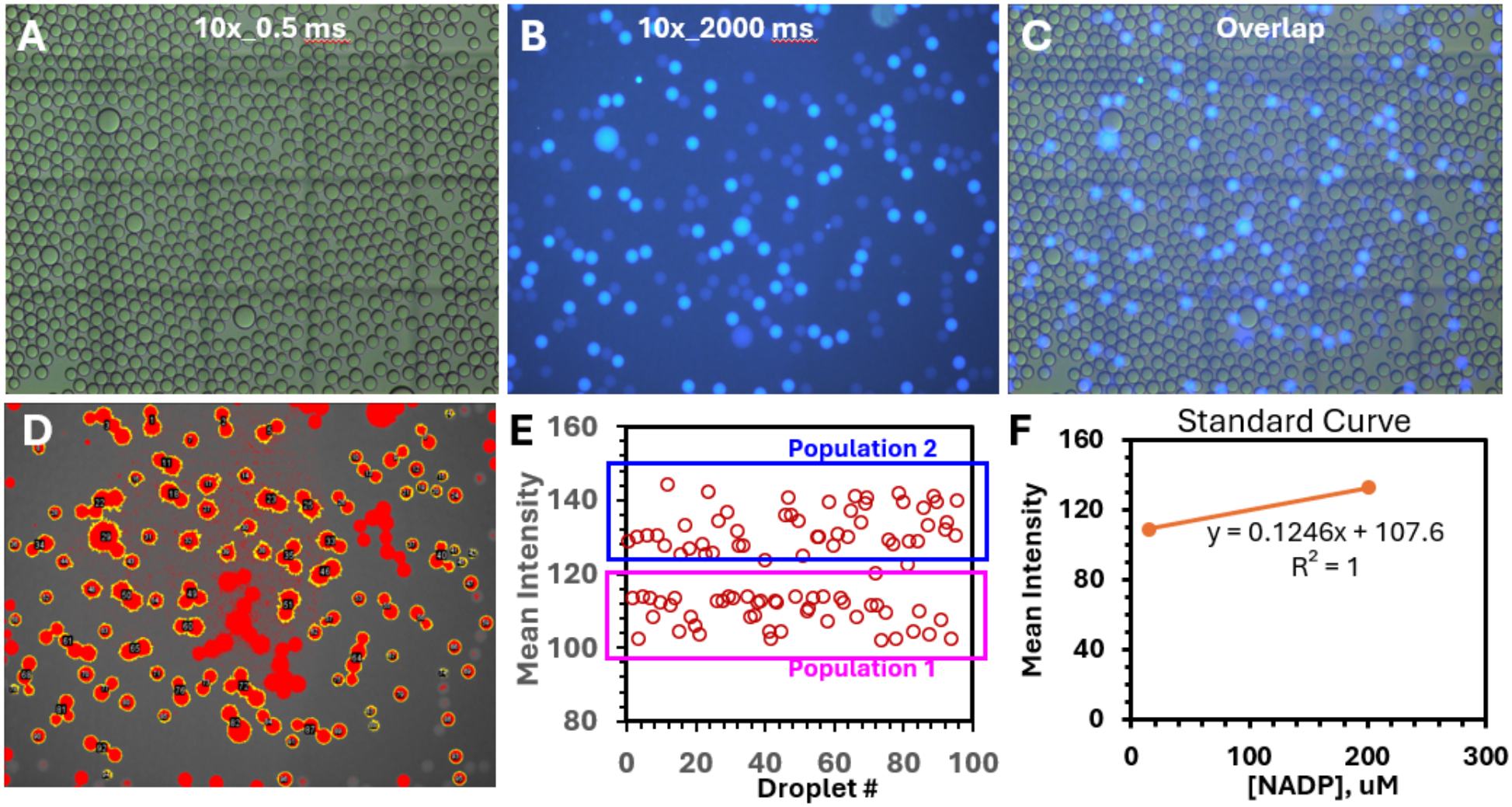
Fluorescence microscopy quantification of populations of primary emulsion (PE) droplets containing NADP standards. 0, 5 and 15uM NADP^+^ standards were mixed in the proportion 2:1:1 and encapsulated in PEs and subjected to 10x magnification. **(A-C)** *Left to Right*: 0.5 millisecond exposure time bright field; 2000 millisecond fluorescence (330-380 nm excitation, > 420 nm, long pass filter) imaging; overlap of bright field and fluorescence imaging. **(D-F)** Quantification of droplet fluorescence intensities. Mean intensity refers to the average intensity of a given droplet. Droplets were classified into bright or dim subpopulations with the threshold set to intensity = 120. Details of image quantification are provided in Methods. 120 was chosen as the intensity cutoff since it is constituted a local minimum in the droplet intensity probability density in Panel E.

### Artificial photosynthetic protocell evolutionary selection with purified enzyme

We next proceeded to encapsulate functional extended fluorescent Calvin cycles within PE and DE droplets, first using purified Rubisco and then using cell-expressed Rubisco. First, we reconstituted the extended Calvin cycle within the droplets using only purified enzymatic components, and by conducting the enzymatic reactions in solution prior to encapsulating this aqueous phase within DEs. The fluorescence-based assay was conducted in one pot (Method 2) format, by raising the reaction temperature from 25 °C to 37 °C after the specified Rubisco reaction time. Separately, the [NADP] was measured by spectrophotometry, and found to be approximately 15uM. DE droplet mixtures were prepared from empty droplets and the droplets containing the ∼15uM NADP produced by the purified Rubisco enzyme, at ratios of 80:20, 90:10, and 95:5. The gating threshold fluorescence was set at the midpoint between the pure empty and ∼15uM NADP droplet fluorescence peaks. The resulting DE droplets were then sorted using FADS. The total population was first gated on well-formed singlets only, based on forward and side scatter. Excitation was carried out using a 420 nm laser. As shown in **Fig. 6**, upon gating on 470 nm fluorescence emission, the distribution of droplet fluorescence intensity clearly shifted to higher fluorescence intensities as the fraction of ∼15uM droplets was increased. In these experiments, the identities of droplets within the negative and positive sorted fractions were not directly evaluated.

**Fig. 6.**
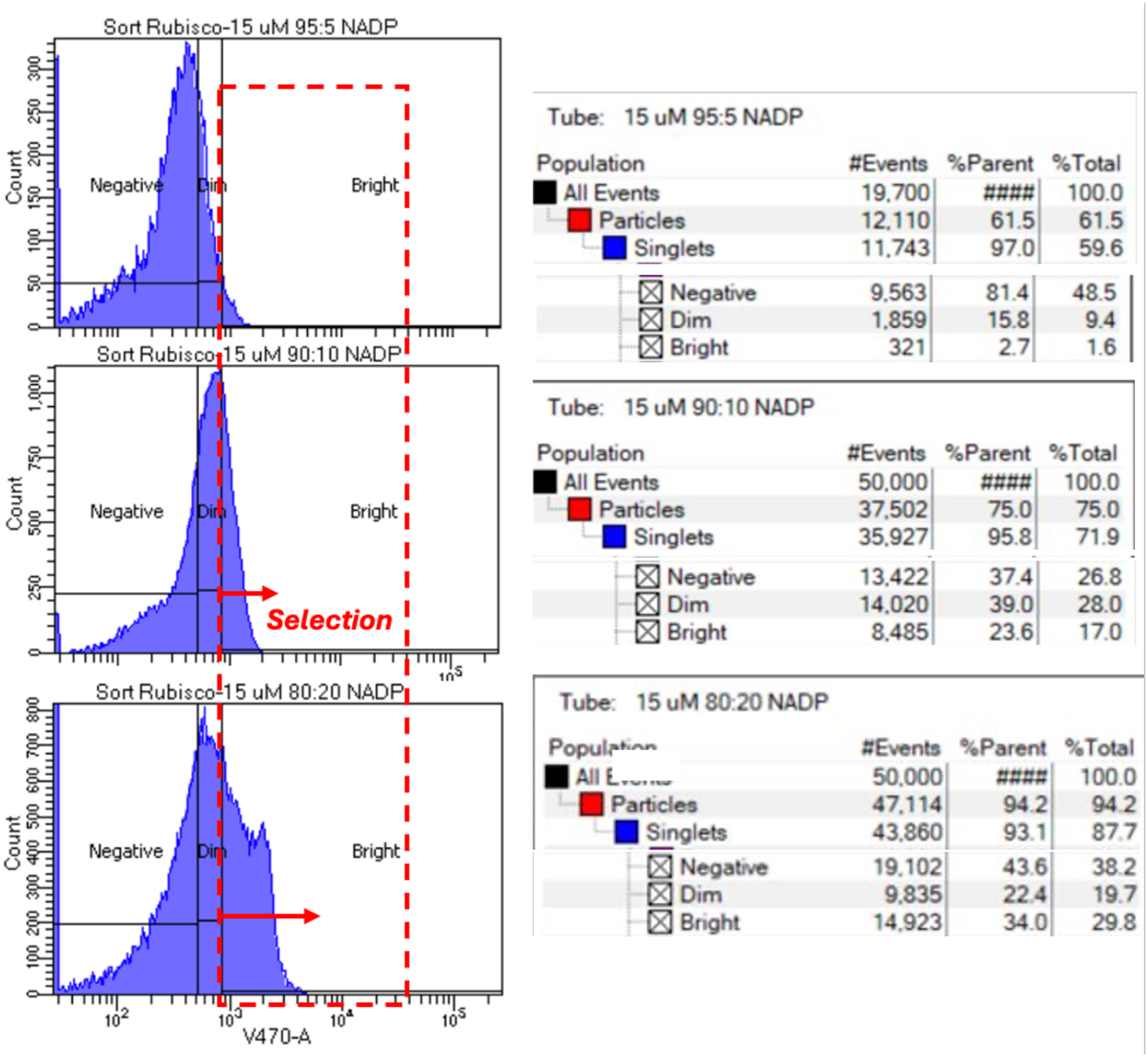
Fluorescence-activated droplet sorting (FADS) of purified Rubisco Calvin cycle droplets. Double emulsion (DE) droplets encapsulating purified reagents and products from the extended fluorescent Calvin cycle, including ∼15uM NADP^+^ formed from NAD^+^ by NADK, were mixed with empty DEs and excited at 420 nm. The singlets category states the percentage of droplets that were well-formed and fit for sorting. The singlet droplets’ light intensity (x-axis) at 470 nm was classified into 3 categories: negative, dim, and bright, to assess the intensity of the droplets and whether the ratios of no Calvin cycle to Calvin cycle droplets aligned with the droplet intensity distributions. The x-axis is intensity of the light emitted by the droplet, and the y-axis is number of droplets with this specific intensity. Droplets were sorted on the basis of 470 nm emission into bright and dim/negative fractions.

Due to NADP^+^ fluorescence, the droplets containing the artificial Calvin cycle were successfully sorted into the positive fractions. As the number of droplets with artificial Calvin cycles increased in comparison to the ones without the Calvin cycle, the number of droplets in the bright region increased proportionately. Fluorescence droplet selection thus successfully separated the droplets into two categories: bright and not bright, based on the presence or absence of Rubisco activity. This capability is relevant to negative, purifying selections that remove inactive or low activity (lower than WT) from variant pools.

### Droplet-based crude enzyme screening assay

Next, we proceeded to reconstitute the extended fluorescent Calvin cycle within microemulsion DE protocells using cell-expressed WT and mutant Rubisco enzymes, for the purpose of evolutionary selection. These studies were carried out a two different cellular concentrations in the aqueous phase (170 million cells / 50uL and 20 million cells / 50uL), for 2 hr and 12 hr reaction times, respectively. The aqueous phase within the primary emulsions contained all the purified components of the extended fluorescent Calvin cycle depicted in **Fig. 1**, with the exception of Rubisco, which was incorporated through the encapsulation of one or more expresser cells within the droplets.

In order to lyse the cells only after they were encapsulated in droplets, we introduced cell lysis buffer and reaction buffer through one inlet channel of the microfluidic chip, and mixed with Rubisco expresser cells loaded through a second inlet channel. By adjusting the lysis buffer concentration and flow rates, it was possible (given the kinetics of lysis and droplet formation) to achieve cell lysis only after cellular encapsulation with the PEs. The PEs were then converted to DEs as described above. The corresponding PE and DE droplets were then evaluated using fluorescence microscopy in a manner similar to that described above for purified Rubisco droplets.

Thereafter, the PE and DE droplets containing mutant and WT cell-expressed Rubisco were compared by fluorescence microscopy. The PEs (**Fig. 7**) were typically brighter than the corresponding DEs. The DEs for 20 million cells / 50uL were evaluated through quantification of the respective droplet intensity distributions (**Fig. 8**). It was observed that the mutant Rubisco droplet intensity distributions (**Fig. 8D-F**) had significantly higher means and/or right tails than the WT Rubisco droplet intensity distributions (**Fig. 8A-C**). The mean droplet intensities closely matched the expected trends observed in **Fig. 3** from the Rubisco reaction time series assays varying cell number and reaction time. The distributions of cell #s / droplet were also evaluated (**Fig. 7E-H**). These distributions had significantly higher coefficients of variation (% CVs) than the corresponding droplet intensity distributions, revealing that droplet intensity converges to a maximum value with increasing cell number and increases only slightly for cellular concentrations above 20-30 million cells / 50uL. At 20 million cells / 50uL, the mode of the distribution is 1 cell / droplet (**Fig. 7G**). The distributions of cell # / droplet closely followed the expected Poisson distributions (**Fig. 7G,H**).

**Fig. 7.**
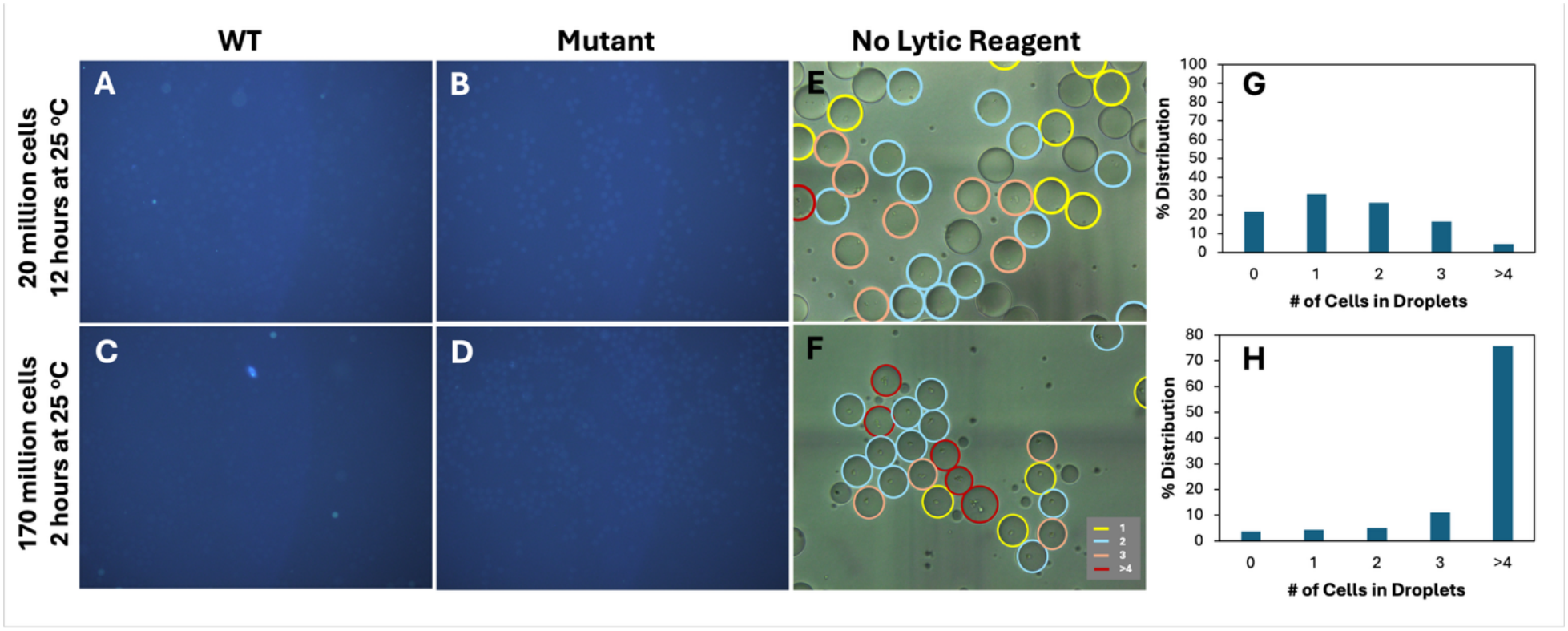
Fluorescence and light microscopy of primary emulsions containing the artificial fluorescent Calvin cycle with cell-expressed Rubisco variants. **(A-D)** Fluorescence microscopy (330-380 nm excitation, > 420 nm emission, long pass); cell #s listed are per 50uL reaction with an exposure time of 2000ms and a magnification of 10x; **(E,F)** Counting of # cells/droplet with an exposure time of 8 ms and a magnification of 40x; **(G,H)** Distributions of # cells/droplet. Mutant = D82G/E49V. The Poisson distribution corresponding to G is (# cells/droplet : probability) 0: 0.14, 1: 0.27, 2: 0.27, 3: 0.18, >= 4: 0.14.

**Fig. 8.**
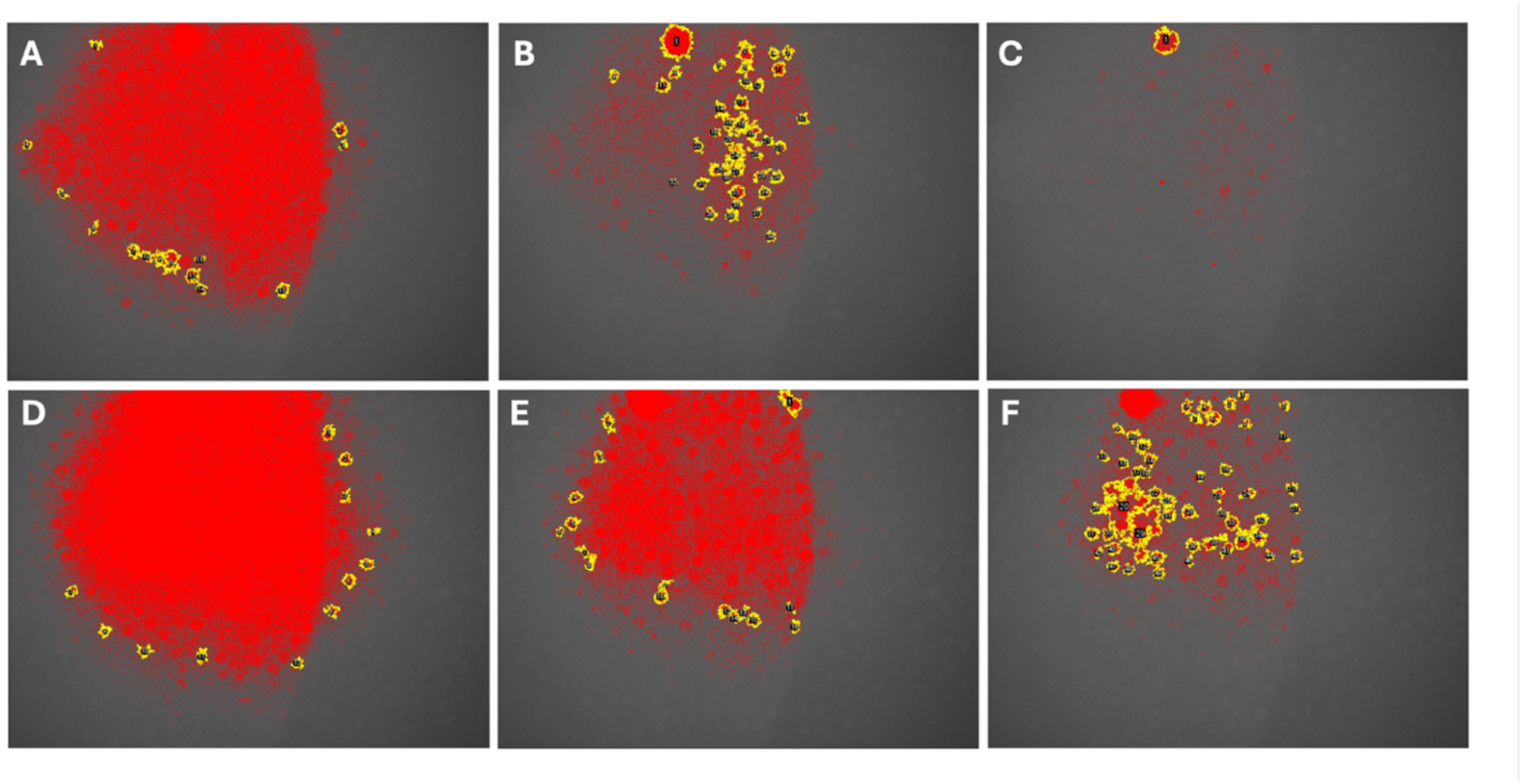
Fluorescence microscopy of photosynthetic double emulsion protocells: imaging quantification. Fluorescence intensities (330-380 excitation, > 420 nm emission, long pass) of double emulsions (DEs) prepared from primary emulsions depicted in Fig. 7 (20 million cells / 50uL reaction) were quantified over various intensity ranges. **(A-C)** WT DE intensities (ranges: >92, >96, >99 in arbitrary dimensionless pixel values, respectively); **(D-F)** mutant (D82G/E49V) DE intensities (ranges: >92, >96, >99 respectively). The figure is color-coded such that the red spots signify protocells that pass a high intensity threshold, the yellow protocells that satisfy a lower threshold and the black protocells that satisfy an even lower threshold. The red regions likewise represent pixels selected above an intensity threshold while the yellow areas represent clusters segmented and measured from said thesholded areas.

### Artificial photosynthetic protocell evolutionary selection with cell-expressed crude enzyme

Next, the cellular DEs analyzed in the previous section were subjected to FADS selection, in a manner analogous to the selections that were conducted on DEs containing purified Rubisco. DNA barcodes were co-encapsulated into each of the two droplet types (WT, mutant) in order to enable quantification of the enrichment of WT and mutant droplets within the positive and negative sorted fractions after sorting via qPCR.

As in **Fig. 9A**, the fluorescence intensity gating threshold was set to the midpoint between the peak intensities of the pure WT and mutant droplet populations. For cellular droplets, peak fluorescence was observed at 355 nm excitation and 420 nm emission (close to the wavelengths used in fluorescence microscopy), which indicated that the absorbance and emission spectra were shifted relative to NADP^+^ in solution. For the pure droplet populations (**Fig. 9A**), it was found that 98% of the pure WT droplets had intensities below the gating threshold (dim range), while 78% of the mutant droplets had intensities above the gating threshold (bright range). The WT and mutant droplets were mixed in 50:50 proportion and sorted using the above fluorescence intensity gate. **Fig. 9B,C** depict the sorting events in terms of side scatter (SSC) and the droplet fluorescence intensity distribution, respectively. 262,000 sorting events passing the FSC/SSC singlet gate (see Methods) were recorded at 92-96% efficiency. Of these, 152,000 DEs were sorted into the negative fraction whereas 110,000 DEs were sorted into the positive fraction.

**Fig. 9.**
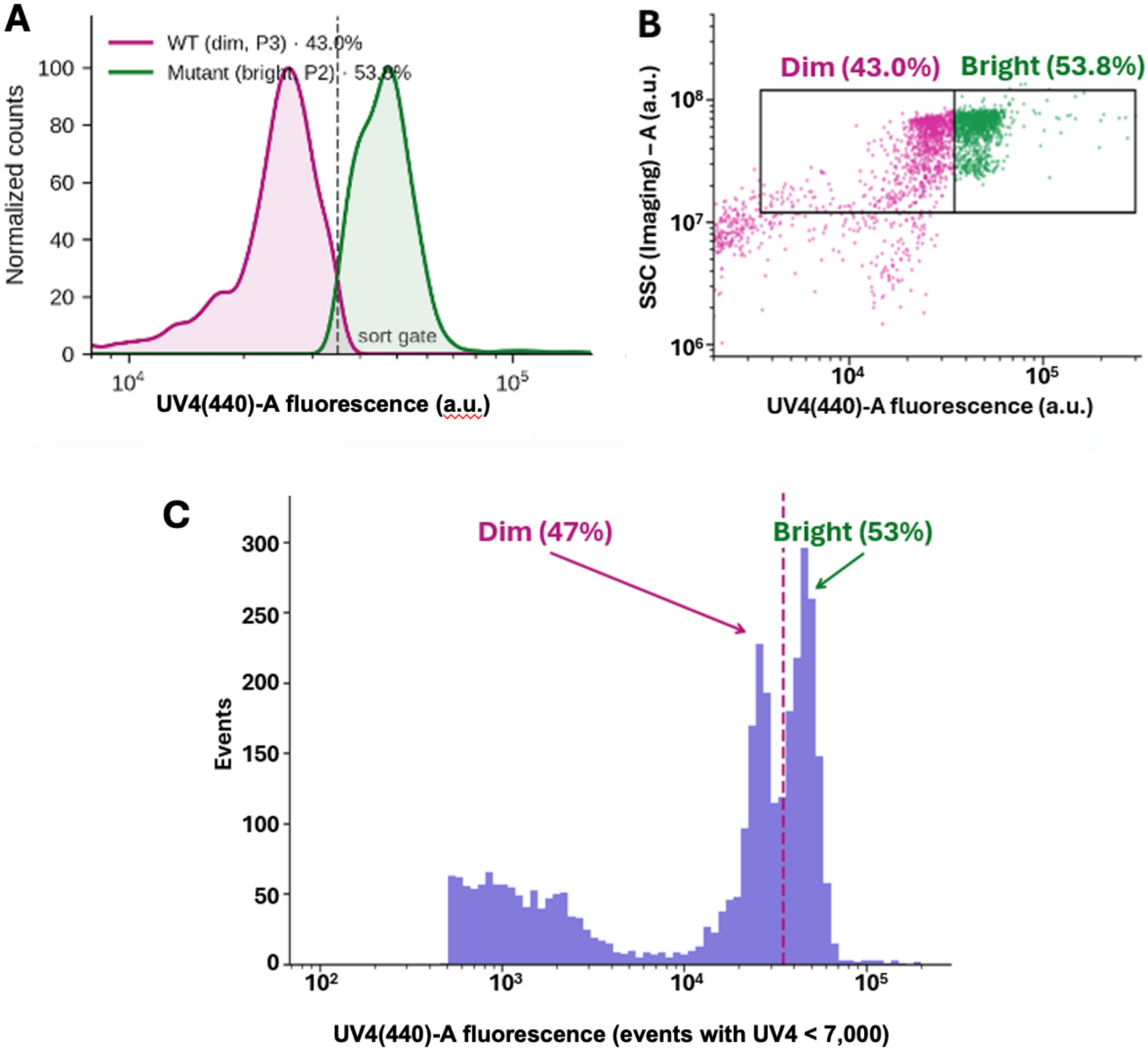
FADS of cellular droplets. Double emulsion droplets encapsulating cell-expressed Rubisco (WT and D82G/E49V mutant) and the artificial fluorescent Calvin cycle were sorted on the basis of fluorescence intensity (355 nm excitation, 440 nm emission). **(A)** Intensity peaks (440 nm emission) for pure WT and mutant droplets used to determine the gating threshold, depicted as a dotted line; **(B)** plot of side scatter (SSC), used to assess droplet morphology, vs 440 nm fluorescence intensity, with the intensity gating threshold depicted separating the boxed populations; **(C)** sorting of 50:50 mixture of WT:mutant droplets.

The WT and mutant droplet compositions of the positive and negative sorted fractions were analyzed via qPCR. It was found that the negative fraction was strongly enriched in WT Rubisco droplets and the positive fraction was strongly enriched in mutant Rubisco droplets.

The fittest synthetic protocells -- with the more efficient Calvin cycles due to higher activity Rubisco enzymes – can be selected from millions of such protocells, and the less fit ones can be discarded, achieving unnatural selection of engineered photosynthesis.

## DISCUSSION

We have presented an ultrahigh-throughput platform based on fluorescence-based selection of photosynthetic protocells for the artificial evolution of Rubisco, the rate-limiting enzyme in photosynthesis. This platform displays high sensitivity in discriminating more active mutant Rubiscos from less active variants and is capable of screening millions of variants per day. Furthermore, the use of the enzyme NADK to convert NAD^+^ produced by the artificial Calvin cycle to NADP^+^ in order to generate a fluorescent signal is highly efficient, significantly simpler, and more scalable than recent alternative proposals to render the Calvin cycle fluorescent, such as RNA biosensors^15^.

The next step is, of course, to screen a large library of mutants encompassing co-mutations with the D82G/E49V double mutation, including protein core mutations that can improve stability and hence expression level. The platform has been demonstrated to be capable of this. We estimate that the protocellular Rubisco selection methodology can accelerate the process of photosynthesis engineering by one hundred-fold or more relative to extant platforms, enabling efficient sampling of the evolutionary fitness landscapes of Rubisco enzymes. It is also straightforward to use such data for deep learning.

Phytoplankton are responsible for almost 50% of carbon fixation. Thus, a 30% increase in the efficiency of carbon fixation via phytoplankton would result in a 15% increase in global carbon capture, while other methods’ projections are several-fold lower. A 20% increase in efficiency would result in a 10% increase, a 30% increase in 15%, and a 40% increase in 20%, while other methods capture only 2%. The rate of excess industrial CO_2_ production will be balanced by that of CO_2_ capture largely by Rubisco, at a particular level of CO_2_ that depends on the activity of Rubisco. For a given mean activity of Rubisco across global photosynthetic bacteria, it is possible to estimate, based on existing data on carbon emissions, the resulting atmospheric level of CO_2_^16^. To reduce atmospheric CO_2_ level to an acceptable value and reduce global temperature, the corresponding Rubisco activity value can be estimated and used as the design target for engineering of the enzyme.

There are many strains of PS bacteria in the world’s oceans, mostly varying by latitude. Diverse Rubisco genes from such bacteria can be included as parent sequences in the generation of combinatorial libraries which are then subjected to ultrahigh-throughput, droplet-based selection using the platform introduced herein. This approach finds further justification from recent work demonstrating the value of exploring natural sequence diversity to improve Rubisco activity. For example, Davidi et al.^17^ searched for fast-carboxylating Rubisco variants by mining genomic and metagenomic data. After identifying and clustering 33,000 unique Rubisco sequences into 1,000 similarity groups, the authors synthesized and tested the carboxylation rates of over 100 representative enzymes within these groups, including representatives from all the major classes of form-II and form-II/III Rubiscos. In the case of plant Rubiscos, Lin et al.^2^ carried out phylogenetic analyses to identify more active Rubisco variants, reconstructing ancient, more active Rubiscos.

Cyanobacteria overexpressing Rubisco have been shown to grow faster with increased photosynthesis^18^. Achieving the goal of further enhanced photosynthetic microorganisms will require the application of synthetic evolution platforms like that reported in this work.

## METHODS

### UV absorbance-based measurement of Rubisco activity: NaHCO_3_ titration

The Rubisco activity was measured by the rate of change of the ultraviolet (UV) absorbance in the NADH using an artificial, reconstituted Calvin cycle. To evaluate the dependance of the reaction rate on the concentration of CO_2_, an NaHCO_3_ titration was used. We first prepared a serial dilution of the NaHCO_3_ solutions ranging from 0 to 50 mM of the compound with a 2-fold dilution, which was comprised of 100 mM Tris with a pH of 8.0, 20 mM MgCl_2_, and 2 mM EDTA. We then prepared the Rubisco enzyme solution (of type PCC7002, generally) with a final concentration of 0.285 mg/ml in the 50 uL reaction), which was followed by dispensing 20 uL of both the serial dilution of NaHCO3 and the Rubisco enzyme solution into each well. Incubation at 25°C followed, as well as the preparation of the substrate solution (with a final concentration of 200 mM RuBP) using a determination buffer comprised of 3 mM ATP, 0.5 mM NADH, 2 U/ml phosphoglycerate kinase (or PGK), and 3 U/ml glyceraldehyde-3-phosphate dehydrogenase (or GAPDH). 10 uL of the RuBP and the determination buffer solution were each dispensed into each well. Finally, the plate was immediately placed on the TeCan microplate, and whilst incubated at 20°C, the absorbance at 340 nm was continuously recorded every 1-2 minutes. All reaction solutions other than the Rubisco enzyme solutions (these must be incubated for 15 mins prior to being added to the reaction mix) are obligated to be prepared on ice, and the specific rate of the reaction was measured as the rate per milligram of enzyme used, or U/mg.

### Artificial fluorescent Calvin cycle: fluorescence-based measurement of Rubisco activity

After running the artificial Calvin cycle with the above protocol for the Rubisco activity assay at 25°C, the reaction temperature was raised to 90°C for 2 min to stop the reaction. Then, to convert NAD^+^ to NADP^+^, we added the *E. coli* NAD kinase (NADK) enzyme at 40% volume per volume (v/v) using a 0.125 ug/ul NADK solution, and raised the temperature to 37°C (Method 1). In Method 2 (one-pot format), the NADK was added to the reaction mixture from the outset. Here, following the allotted time for the Rubisco reaction, the temperature was raised to 37°C in the PCR machine for the specified NADK reaction time. We then added 10 uL of both the Quest Fluor NADP probe (component A) and the assay solution (component B) into each well and mixed thoroughly. This was followed by incubating the reaction at room temperature for between 10 and 20 minutes whilst being shielded from light throughout. We added 7.5 uL of the enhancer (component C) to each well, rendering the total volume of the NADP assay 52.5 uL per well, and performed a fast centrifugation using the mini-plate spinner to remove bubbles. We then inserted the plate into the TeCan fluorescence plate reader, started the program with the 20-minute incubation in the dark room included, and monitored the increase in increase in fluorescence at 480 nm with excitation at 420 nm.

### Bacterial strains, plasmids, and chemicals

Escherichia coli BL21-DE3 expression hosts were purchased from Lucigen. We synthesized the codon-optimized LS-SS-RBX Rubisco PCC7002 WT and mutant genes (large Rubisco subunit, small subunit, folding chaperone; LS: 1-471, SS: 1-111, RbcX: 1-132) at WuXi AppTec (Shanghai, China). The Rubisco genes were inserted into the *Nde*I/*Xho*I sites of the pET30a vector. Two strong promoters (T7 and TRC) were added for overexpression of the protein. A C-terminal His-tag was added at the C-terminus of LS to facilitate protein purification using IMAC chromatography. Restriction enzymes were procured from New England Biolabs Inc. (MA). All primers were then synthesized at Integrated DNA Technologies (Iowa). DNA sequencing was carried out at GENEWIZ (NJ). Chloramphenicol and IPTG were purchased from Sigma-Aldrich (MO). The NADK was procured from MedChemExpress (NJ), and All other chemicals, including Calvin cycle enzymes, ATP, NADH, RuBP, and NAD^+^, were of the highest purity available, purchased from either Sigma-Aldrich or VWR International.

### Generation of expresser cells and cell lysis

For the generation of the expresser cells, we grew 5 ml of TB – Kanamycin+ Chloramphenicol with the Rubisco WT enzyme overnight at 37°C and at 200 RPM. We then inoculated 1% of the expresser cells into 400 ml of the Kanamycin+ Chloramphenicol and monitored the optical density at 600 nm from between 0.4 and 0.5. This was followed by adding 0.25 mM IPTG to induce protein expression. We then grew the cell culture at 200 RPM, 18hrs, and 37°C, and resuspended, harvested and centrifuged the cells in 10 ml of a cell wash buffer composed of 50 mM of Tris-HCl, with a pH of 7.9, 50 mM of dextrose, and 1 mM each of EDTA and PMSF. The cells were then centrifuged and resuspended a second time in 5 ml of the above cell wash buffer, with the cells having been stored in –80°C overnight. The above method was used for WT cells. For the mutant cells, rather than growing the cell culture for 18 hrs, we grew it for 4 hrs and kept all other settings. To produce the cell lysate, the cell suspensions were incubated for 15 mins at room temperature with 200 ug/ml of lysozyme. Following incubation, an equal volume (approximately 5 ml) of lysis buffer composed of 50 mM of HEPES with pH = 8.0, 500 mM NaCl, 20 mM imidazole, 10% Glycerol, 0.05% Tween20, 0.5 mM of TCEP, 0.1 mg of benzonase/1L culture, and a complete EDTA free protease inhibitor with 1 tab per 100 ml.

### Rubisco protein complex purification

Firstly, with multiple additions, we gradually added 20% streptomycin concentrate solution to the supernatant while stirring at 4°C until the final concentration of the streptomycin was 4%. For a clear supernatant, we then centrifuged the solution at 16,000*g for 10 minutes at 4°C, at which point it was ready for IMAC column loading (the HisPur NiNTA Resin 5ml). This was followed by creating the His-Tag protein via 2-step purification and washing the IMAC with 10 ml of an equilibration column buffer containing 10 mM Tris-HCl with pH 7.9, 50 mM KCl and 20 mM of Imidazole. After purification and washing, the supernatant was loaded and 40 ml of IMAC A buffer was used to wash the column. Using the IMAC B buffer in 500 ul fractions, with a total of 10 fractions, we eluted the protein and collected the fraction after having run the elution of the HiLoad 2660 Superdex 200 SEC column and having eluted with an SEC buffer comprised of 20 mM of HEPES (pH = 8.0), 200 mM of NaCl and 5% glycerol. Finally, we saved all samples, ran them on the SDS-PAGE and dialyzed the samples overnight in the dialysis buffer to concentrate the final protein.

### Primary and double emulsion droplets preparation

We employed a computer-controlled microfluidics device to prepare (1) a water-in-oil primary emulsion (PE) and (2) a water-in-oil-in-water double emulsion (DE). We additionally prepared the monodisperse primary emulsion and then the double emulsion (secondary) droplets. We then prepared the expresser with the above protocol, and used FluoSurf (2% in HFE7500; Dolomite) as the oil phase. We used Dolomite’s uEncapsulator system and 30 um of fluorophilic chip to generate a 20 um monodispersed PE following the protocol of the manufacturer. As for the DE preparation, we loaded one channel of the reservoir chip with PEl with the other channel being filled with FluoSurf as a spacer fluid. Each of the three P-pumps were loaded with the outer carrier phase driving the PE and spacer fluid into the 30 um hydrophilic chip. The typical flow rated for the DE preparation were as follows: 0.8 ul/min for the P1 and P2 pumps, whereas 8 ul/min for the P3-pump, which all together generated 30 um of DE. The droplet generation was monitored by a high-speed and in-built camera. To prepare the DE, we used a 30 um hydrophilic chip, and used an outer carrier phase contaning 1% Tween-20 and 2% Pluronix F68 in 1PBS. The DE encapsulation of PEs containing a limited number of bacterial cells was verified separately. Finally, to isolate the DNA from the sorted samples, we removed the excess sheath fluid from the high fluorescence sample and then mixed it with the 2* volume of 1H, 1H, 2H, and 2H-perfluoro-1-octanol to break the droplets.

### Microscopic imaging of droplets

The droplet intensities of the DE and the PE were quantified and visualized via fluorescence microscopy. The DE (or the PE) samples were prepared by mixing 0.5 uL of the DE droplets with 1.5 uL of 1x TBS-T buffer (or oil), and 20 uL of the sample was loaded into the C-Chip. We used a Leica DM750 microscope with LED illumination and used the O/U (DAPI) channel with an excitation ranging from 330-380 nm, and emission > 420 nm (long pass filter) for the droplets. The excitation wavelength of this channel matches that of the cellular droplet FACS sorting (355 nm excitation, 440 nm emission). We used the Huang method within ImageJ for droplet intensity quantification, which uses a Fuzzy thresholding method based on Shannon’s entropy, minimizing the measures of fuzziness. Rather than separating pixels into a binary format of black and white, it treats the membership of pixels as “fuzzy” and finds a threshold value which minimizes the ambiguity of the histogram’s gray-level distribution. A pixel-intensity cutoff (either manual or via an auto-thresholding algorithm) was applied to the grayscale images to isolate the bright droplets in red. Then, ImageJ scanned the red thresholded mask using user-defined filter for Size (100-10000) and Circularity (0 – 1.0) to ignore background noise or oversized merged droplets. Those droplets meeting size and shape criteria were traced with a yellow ROI outline and assigned a sequential ID number (visible inside the outlines), generating the spatial distribution and individual measurements (such as area, count, and mean intensity) for each panel.

### Microfluidic cell lysis within the droplets

Fresh cells are required and need to be cultivated and lysed directly before the PE prep to inoculate cells; therefore, we completed the above. As for the OD600 measurement for the cell number, our goal was to observe the droplets’ fluorescent signal. Thus, we used a larger number of cells despite the possibility of having multiple cells per droplet and quantified the total cell numbers as well as the total droplet numbers. We then calculated the weighted average of the number of cells per droplet to estimate the number of cells for a single droplet. This was followed by preparing the Rubisco continuous reaction mix along with the NADK, the cells, and the 2 NADP components, as well as two samples as follows: (1) Mutant cells without RuBP or NaHCO_3_ components and (2) Mutant cells with the reaction components.

We then began making the PE and loaded both the reaction buffer and the lysis into one channel, the previous steps components into another channel. This was followed by PE incubation at 25°C for 1 hr, followed by 37°C for 2 hrs. This stage involves two main components: (1) checking beneath the microscope regarding whether the fluorescent signal was differentiable in comparison to control, which signifies the functionality of the method and (2) initiating this step the same day, placing the post reaction PE samples in the Thermo cycler at 4°C overnight, and performing the following steps the next day. Following incubation, we checked under the microscope again, prepared the DE, and once again checked beneath the microscope. The final concentrations of the channel 1 reagents, all placed within initial buffer were as follows: MIB (1x), NaHCO_3_ (10 mM), PCK (2 U/ml), GAPDH (3 U/ml), ATP (3 mM), NADH (0.5 mM), RuBP (0m2 mM), NADK (4.5 ug per 90 ul reaction), Cells (volume = 10 uL), NADP_A (volume = 36 uL), and ddH_2_O (volume = 1.2 uL). The final 3 reagents have undisclosed concentrations; therefore, only the volumes are listed.

### Fluorescence-activated droplet sorting

Fluorescence-activated droplet sorting was conduced on a FACSDiscover S8. Separation was carried out with 355 nm excitation and 440 nm detection for cellular samples and the 420/470 nm for solution samples. Only FSC/SSC singlets were targeted for sorting (P1 population). Gate chain within FACSChorus workspace: All Events -> Scatter Gate (LightLoss Violet-A x SSC (Imaging)-A) -> SSC singlets -> FSC singlets -> P1 (selects based on round morphology) -> Readout: UV440 – 355 nm excitation, 440 nm detection-> Bright = UV440 > 3×10^4^ (depicted as dotted vertical line, fluorescence intensity gating threshold). A negative control <= UV440 < 18,000 was used for defining the background signal. Samples were collected as UV440Bright (UV440 > 3×10^4^), UV440Dim for downstream processing. To isolate DNA from sorted samples, the excess sheath fluid was removed from the sorted samples and then mixed with 2* volume of 1H, 1H, 2H, 2H-perfluoro-1-octanol (PFO) to break the droplets, followed by qPCR or Sanger sequencing to quantify the enrichment of each clone.

## Supporting Information

**Table S1.**
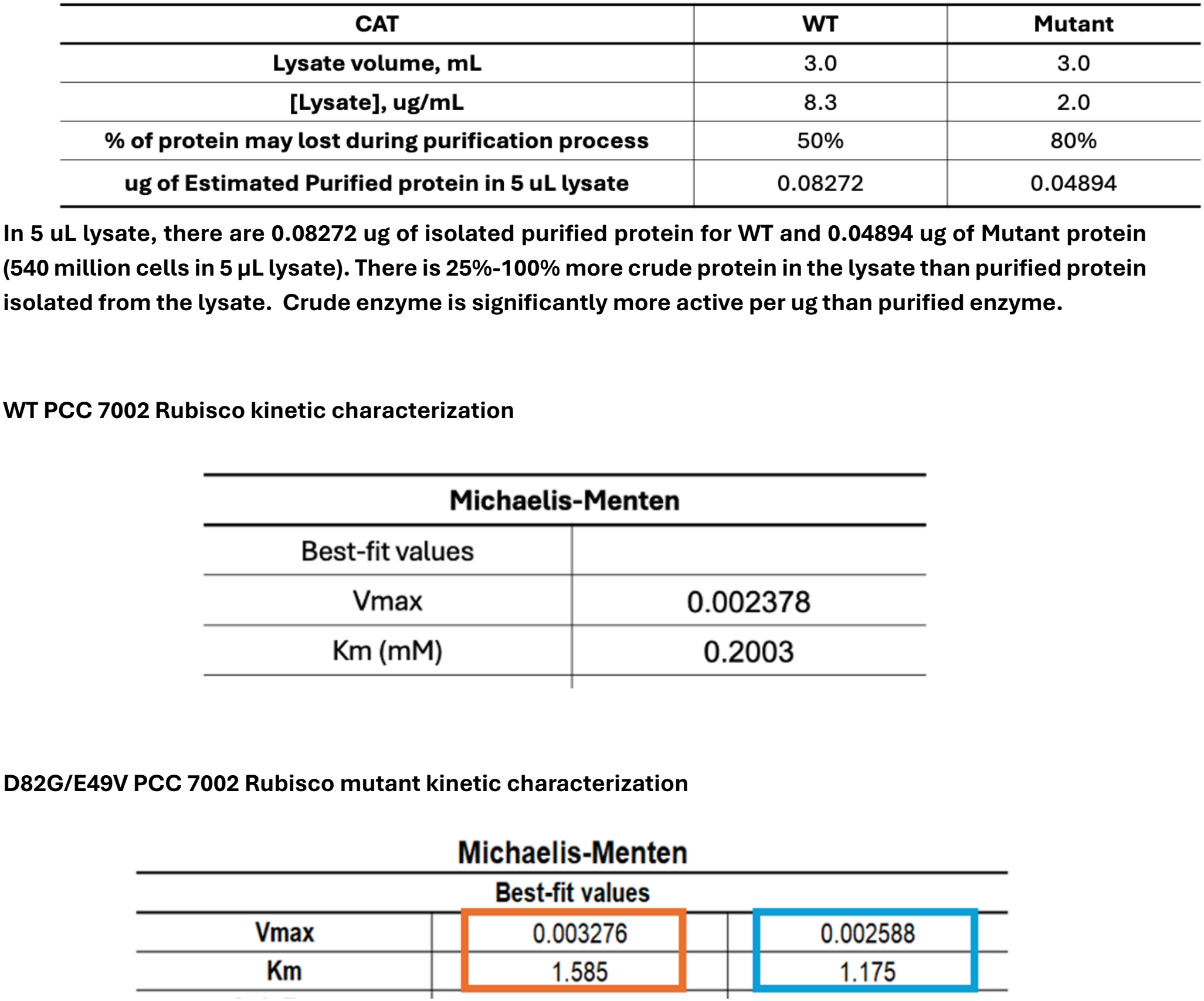
Cellular expression level and kinetic characterization of WT (left) and D82G/E49V mutant (right) PCC 7002 Rubisco enzymes.

| **CAT** | **WT** | **Mutant** |
|---|---|---|
| **Lysate volume, mL** | 3.0 | 3.0 |
| **[Lysate], ug/mL** | 8.3 | 2.0 |
| **% of protein may lost during purification process** | 50% | 80% |
| **ug of Estimated Purified protein in 5 uL lysate** | 0.08272 | 0.04894 |
| **WT PCC 7002 Rubisco kinetic characterization** |  |  |
| **Michaelis-Menten** |  |  |
| Best-fit values |  |  |
| Vmax | 0.002378 |  |
| Km (mM) | 0.2003 |  |
| **D82G/E49V PCC 7002 Rubisco mutant kinetic characterization** |  |  |
| **Michaelis-Menten** |  |  |
| **Best-fit values** |  |  |
| **Vmax** | 0.003276 | 0.002588 |
| **Km** | 1.585 | 1.175 |
| [illegible] |  |  |

**In 5 uL lysate, there are 0.08272 ug of isolated purified protein for WT and 0.04894 ug of Mutant protein (540 million cells in 5 µL lysate). There is 25%-100% more crude protein in the lysate than purified protein isolated from the lysate. Crude enzyme is significantly more active per ug than purified enzyme.**

